# GenomeSafeBench: Membership-Inference Auditing of Synthetic Single-Cell Expression Data

**DOI:** 10.64898/2026.12.06.771744

**Authors:** Ushashi Bhattacharjee, Tirtho Roy

## Abstract

Generative models trained on single-cell RNA sequencing (scRNA-seq) data are proposed as a way to share synthetic cells when the real measurements cannot be released. Whether such a release protects the cells used for training depends on what an adversary can access, and an audit that reports a single attack score hides that dependence. We present GenomeSafeBench, a membership-inference benchmark for synthetic scRNA-seq data. It trains four generator families, namely a generative adversarial network (GAN), a variational autoencoder (VAE), a diffusion model and an autoregressive Transformer, under four training mechanisms on 11 public datasets in 736 completed runs, and it attacks each trained generator with a model-access and a release-only membership-inference attack. Attacker access reverses the ranking of the generators. In the primary grid, the model-access attack finds the most leakage in the Transformer, with an area under the curve (AUC) of 0.710, and the least in the VAE (0.527), whereas the release-only attack finds the most in the VAE (0.535) and the least in the Transformer (0.504). The reversal between the VAE and the Transformer holds on each of the 11 datasets. Global gradient clipping without noise changes the worst-attack AUC by less than 0.005 on matched datasets and seeds. Differentially private stochastic gradient descent (DP-SGD) brings every attack to near chance, including at a noise level for which the privacy accountant reports an unbounded privacy loss, so these attacks cannot separate a formal guarantee from its absence. DP-SGD also lowers fidelity on highly variable genes and makes the synthetic cells easier to detect.

**Project page:** https://genomesafebench.github.io

## 1 Introduction

Single-cell RNA sequencing (scRNA-seq) measures the expression of thousands of genes in each of many cells from a tissue sample. Deep generative models of these measurements (Lopez et al. 2018; Cui et al. 2024) can produce synthetic cells, and a synthetic release is attractive when the real data cannot be shared. The release, however, comes from a model fitted to real cells, and a model can retain information about the specific cells on which it was trained. Membership inference attacks (MIAs) make that risk testable: given a candidate cell, an adversary decides whether the cell was in the training set (Shokri et al. 2017; Yeom et al. 2018). In genomics, membership itself can be sensitive, since the presence of a sample in a study cohort can reveal a diagnosis (Homer et al. 2008).

A model that reproduces the training distribution closely may also reproduce individual training cells, so an audit has to measure fidelity and leakage together. An audit also has to test the protection mechanisms applied during training. Hashimoto and Shimizu (2024) report that gradient clipping reduces the risk of membership inference for a GAN trained on human genome sequences from the 1000 Genomes Project. That evaluation covers one generator family on one dataset. More generally, empirical attacks give lower bounds on privacy loss that can lie far from the formal bound (Jagielski, Ullman, and Oprea 2020), and synthetic releases do not give a predictable privacy gain (Stadler, Oprisanu, and Troncoso 2022).

**Guiding assumption**.

A leakage number for a synthetic release can be interpreted only together with the adversary it assumes, the fidelity of the release and the formal guarantee, if any, of the training procedure. Protection mechanisms should be compared on matched datasets and seeds.

We present **GenomeSafeBench**, a benchmark that treats a synthetic scRNA-seq release as an artefact under forensic examination. GenomeSafeBench trains four generator families under four training mechanisms on public scRNA-seq datasets and attacks each trained generator with a model-access and a release-only attack. Figure 1 shows the audited data flow, the two adversaries and the four outputs of the audit. We report fidelity, empirical leakage, formal accounting and compute separately, because a low attack score is evidence about one attack and does not certify privacy.

**Figure 1.**
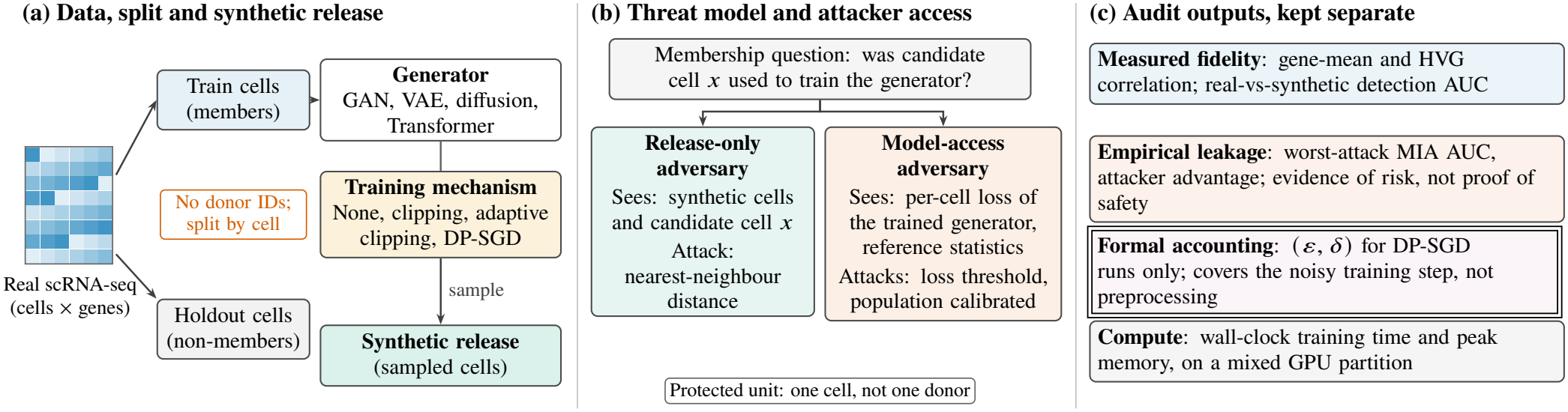
Overview of GenomeSafeBench (conceptual drawing). (a) Data split and release. (b) Adversaries and their attacks. (c) Audit outputs, with formal accounting (DP-SGD runs only) marked by a double border.

The evaluation addresses four questions: whether fidelity predicts leakage (RQ1), whether attacker access changes the conclusion (RQ2), whether gradient clipping reduces leakage (RQ3), and what DP-SGD changes in leakage, fidelity and detectability (RQ4). Across 736 completed runs on 11 datasets, attacker access reverses the ranking of the generators by leakage, global gradient clipping changes the worst-attack AUC by less than 0.005 on matched comparisons, and DP-SGD brings the attacks to chance even at a noise level for which the accountant reports *ε* = ∞.

In summary, this work makes the following contributions.

- GenomeSafeBench, an audit protocol and benchmark for synthetic single-cell data that separates measured fidelity, empirical leakage, formal accounting and compute, and states which attacker each leakage number assumes (Figure 1).
- Evidence that attacker access reverses the ranking of generators by leakage, and that generators with similar gene-mean fidelity differ in leakage (Figure 2).
- Matched comparisons showing that global gradient clipping has no material effect on leakage, and that attacks on DP-SGD generators fall to chance even where the accountant gives no guarantee (Figures 2c, 3 and 4).
- A reporting checklist for membership-inference audits of synthetic data (Section 6).

**Figure 2.**
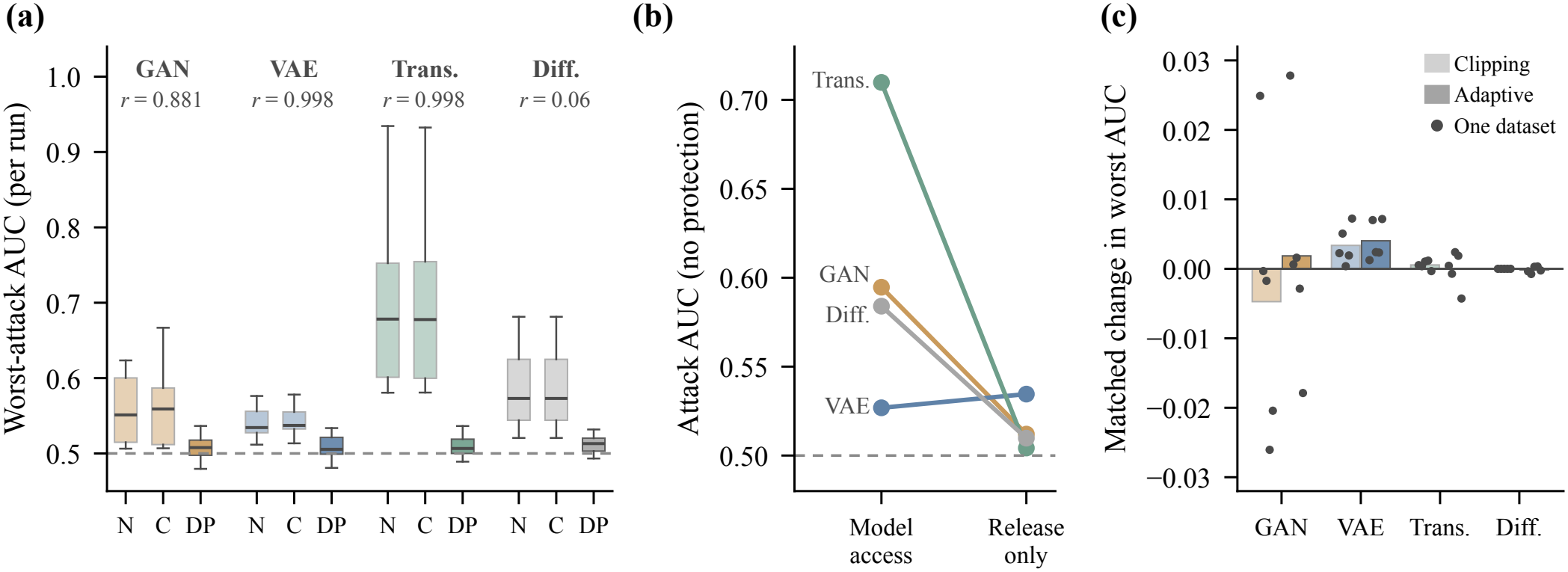
Fidelity, attacker access and clipping. (a) Worst-attack AUC per run (N, none; C, clipping; DP, DP-SGD); *r*, gene-mean correlation without protection. (b) Attack AUC without protection, mean of 25 runs. (c) Change from no protection, matched on dataset and seed; bars, mean of five datasets.

## 2 GenomeSafeBench

### Threat Model

The protected unit in this audit is a single cell. For each run, the data owner samples at most 6,000 cells, splits them 80/20 into training cells (members) and holdout cells (non-members) within each cell type, trains a generator on the members, and releases synthetic cells. The datasets carry no donor identifiers, so cells from one donor can fall on both sides of the split, and a cell-level result does not establish donor-level protection.

We distinguish two adversaries (Figure 1b). The *release-only* adversary holds the synthetic cells and the candidate, as a recipient of a synthetic dataset would, and runs a nearest-neighbour attack that scores a candidate by its distance to the closest synthetic cell (Chen et al. 2020; Hilprecht, Härterich, and Bernau 2019). The *model-access* adversary can evaluate the trained generator’s loss on the candidate and runs a loss-threshold attack (Yeom et al. 2018). The benchmark also computes a variant, inspired by the likelihood ratio attack of Carlini et al. (2022) but without shadow models, that standardises the loss by the mean and standard deviation of the non-member losses. A monotone transformation of a score leaves its AUC unchanged, so this variant equals the loss attack for the GAN and the Transformer. For the VAE and the diffusion model, the two differ only through the randomness of the loss estimates, by at most 0.016 and 0.072 in AUC. We therefore report the two distinct attacks.

### Generators

The GAN (Goodfellow et al. 2014) uses fully connected generator and discriminator networks with a binary cross-entropy loss. The VAE (Kingma and Welling 2019) uses a Gaussian latent space. The diffusion model follows the TabDDPM noise-prediction formulation (Kotelnikov et al. 2023; Ho, Jain, and Abbeel 2020). The autoregressive Transformer models the 256 features with the highest variance in the training cells, each discretised into 16 levels, and uses only layers that Opacus supports.

### Training Mechanisms

*None* is unprotected training. *Gradient clipping* rescales the batch gradient to a maximum global norm *C* = 1 without noise, a baseline motivated by Hashimoto and Shimizu (2024). *Adaptive clipping* replaces *C* with an exponential moving average (decay 0.99) of the global gradient norm. *DP-SGD* clips per-example gradients to norm *C* and adds Gaussian noise with multiplier *σ* (Abadi et al. 2016), with *δ* = 10^*−*5^ and the Rényi accountant of Opacus (Mironov 2017; Yousefpour et al. 2021). For the GAN, only the discriminator sees real cells and is trained with DP-SGD. The runs draw shuffled fixed-size batches, whereas the accountant assumes Poisson sampling, so the reported *ε* values describe the intended mechanism rather than the one that ran. The guarantee also does not cover the scaling statistics or the Transformer’s feature selection, both computed on the training cells.

### Attacks

Let *l*_*θ*_(*x*) be the loss of the trained generator on cell *x*, let *S* be the set of synthetic cells, and let a larger score indicate membership. The two attacks score a candidate as

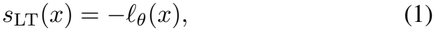

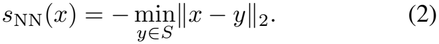

The loss in Eq. 1 is the reconstruction cross-entropy for the VAE, the noise-prediction error at one quarter of the diffusion steps for the diffusion model and the negative log-likelihood of the binned features for the Transformer; for the GAN, the discriminator’s logit replaces −*l*_*θ*_. Eq. 2 uses up to 2,000 synthetic cells and, for the Transformer, its 256-feature space.

### Metrics

Fidelity is measured against training cells by the Pearson correlation between real and synthetic per-gene means, the same correlation restricted to the 256 highly variable genes (HVG), and the AUC of a logistic-regression classifier that separates real from synthetic cells under three-fold cross-validation. For the Transformer, fidelity is computed on its 256-feature panel and is therefore not comparable with the other generators on the full panel. For each attack *a*, AUC_*a*_ is the AUC of *s*_*a*_ on members against non-members, and the attacker advantage is

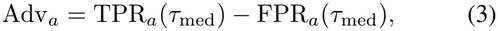

where TPR and FPR are the true-positive and false-positive rates at the median score *τ*_med_. The worst-attack AUC of a run is max_*a*_ AUC_*a*_. Because the worst attack is chosen with the membership labels, it is an optimistic estimate for an adversary who must pick an attack in advance. For the detection classifier we also report the orientation-free detectability

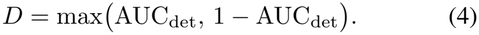

Compute is wall-clock training time and peak GPU memory.

## 3 Experimental Setup

### Datasets

We use public scRNA-seq panels prepared with the genomap preprocessing (Islam and Xing 2023), from pancreatic islets, lung, oesophagus, spleen, T cells and multi-tissue atlases. The 11 datasets contain 457 to 94,129 cells, 752 to 2,000 features and 4 to 28 annotated cell types. Counts are transformed by log(1 + *x*) and scaled per feature to [0, 1] with minima and maxima computed on the training cells. Runs have 366 to 4,802 training cells and 91 to 1,203 holdout cells. Table 2 lists the datasets.

**Table 1.** Primary grid, mean of 25 runs per row. Mech., mechanism; Det., detection AUC; Loss and NN, model-access and release-only attack AUC; Worst, worst-attack AUC (SD over five dataset means); Adv., advantage. Adaptive clipping’s worst-attack AUC is within 0.007 of clipping’s in every row.

| Model | Mech. | Gene *r* | HVG *r* | Det. | Loss | NN | Worst | Adv. |
|---|---|---|---|---|---|---|---|---|
| GAN | None | 0.881 | 0.447 | 0.971 | 0.595 | 0.512 | 0.598 (0.130) | 0.121 |
| GAN | Clip | 0.880 | 0.414 | 0.982 | 0.589 | 0.511 | 0.594 (0.118) | 0.117 |
| GAN | DP | 0.774 | 0.484 | 1.000 | 0.502 | 0.504 | 0.508 (0.008) | 0.014 |
| VAE | None | 0.998 | 0.986 | 0.723 | 0.527 | 0.535 | 0.540 (0.010) | 0.054 |
| VAE | Clip | 0.998 | 0.986 | 0.704 | 0.529 | 0.537 | 0.543 (0.012) | 0.060 |
| VAE | DP | 0.975 | 0.891 | 0.995 | 0.501 | 0.505 | 0.509 (0.009) | 0.018 |
| Trans. | None | 0.998 | 0.978 | 0.395 | 0.710 | 0.504 | 0.710 (0.135) | 0.267 |
| Trans. | Clip | 0.998 | 0.978 | 0.390 | 0.710 | 0.504 | 0.710 (0.135) | 0.265 |
| Trans. | DP | 0.994 | 0.781 | 0.845 | 0.502 | 0.504 | 0.510 (0.008) | 0.017 |
| Diff. | None | 0.060 | 0.017 | 1.000 | 0.584 | 0.510 | 0.588 (0.059) | 0.130 |
| Diff. | Clip | 0.060 | 0.017 | 1.000 | 0.584 | 0.510 | 0.588 (0.059) | 0.130 |
| Diff. | DP | −0.001 | 0.009 | 1.000 | 0.503 | 0.504 | 0.512 (0.006) | 0.022 |

**Table 2.**
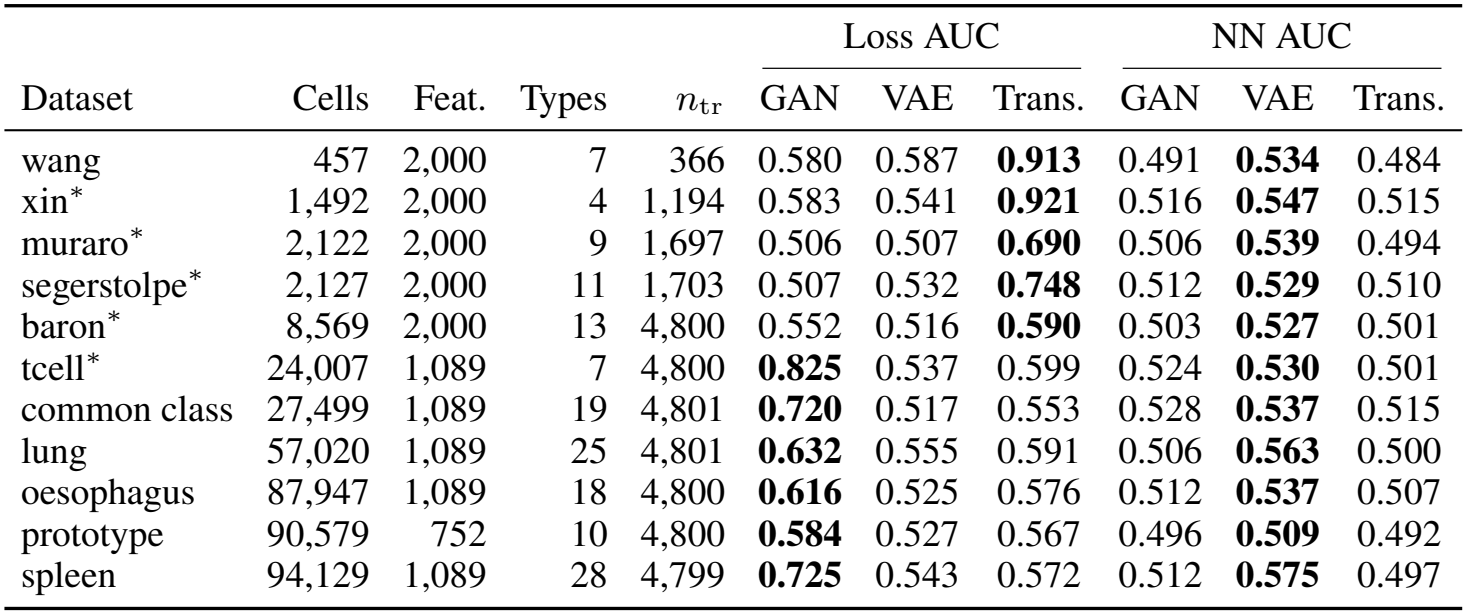
Datasets and unprotected attack AUC per dataset (seed mean). Feat., features; *n*_tr_, mean training cells per run; ^*\**^, primary grid; bold, highest AUC per attack.

|  |  |  |  |  | Loss AUC |  |  | NN AUC |  |  |
| Dataset | Cells | Feat. | Types | *n*<sub>tr</sub> | GAN | VAE | Trans. | GAN | VAE | Trans. |
|---|---|---|---|---|---|---|---|---|---|---|
| wang | 457 | 2,000 | 7 | 366 | 0.580 | 0.587 | **0.913** | 0.491 | **0.534** | 0.484 |
| xin<sup>*</sup> | 1,492 | 2,000 | 4 | 1,194 | 0.583 | 0.541 | **0.921** | 0.516 | **0.547** | 0.515 |
| muraro<sup>*</sup> | 2,122 | 2,000 | 9 | 1,697 | 0.506 | 0.507 | **0.690** | 0.506 | **0.539** | 0.494 |
| segerstolpe<sup>*</sup> | 2,127 | 2,000 | 11 | 1,703 | 0.507 | 0.532 | **0.748** | 0.512 | **0.529** | 0.510 |
| baron<sup>*</sup> | 8,569 | 2,000 | 13 | 4,800 | 0.552 | 0.516 | **0.590** | 0.503 | **0.527** | 0.501 |
| tcell<sup>*</sup> | 24,007 | 1,089 | 7 | 4,800 | **0.825** | 0.537 | 0.599 | 0.524 | **0.530** | 0.501 |
| common class | 27,499 | 1,089 | 19 | 4,801 | **0.720** | 0.517 | 0.553 | 0.528 | **0.537** | 0.515 |
| lung | 57,020 | 1,089 | 25 | 4,801 | **0.632** | 0.555 | 0.591 | 0.506 | **0.563** | 0.500 |
| oesophagus | 87,947 | 1,089 | 18 | 4,800 | **0.616** | 0.525 | 0.576 | 0.512 | **0.537** | 0.507 |
| prototype | 90,579 | 752 | 10 | 4,800 | **0.584** | 0.527 | 0.567 | 0.496 | **0.509** | 0.492 |
| spleen | 94,129 | 1,089 | 28 | 4,799 | **0.725** | 0.543 | 0.572 | 0.512 | **0.575** | 0.497 |

### Cohorts

The *primary* grid crosses four generators, four mechanisms, five datasets (baron, muraro, segerstolpe, tcell and xin) and five seeds; all 400 runs completed. In the *extension* cohort, every generator is trained without protection and with DP-SGD on all 11 datasets with three seeds. The extension cohort adds 144 runs beyond the primary grid. In the *DP sweep, σ* ∈ {0.2, 0.5, 1, 2, 4} is varied at *C* = 1 and *C* ∈ {0.1, 0.5, 1, 2, 5} at *σ* = 1 on xin and baron with three seeds (192 runs). In total, the benchmark comprises 736 completed runs.

### Implementation

All generators train for 100 epochs with Adam and a batch size of 64. DP-SGD uses Opacus with the same batch size and number of epochs. Runs used a shared GPU partition with five GPU types, and the GPU type was not recorded per run, so we compare training time only within an architecture.

### Statistical analysis

For claims about generalisation across datasets, we treat the dataset as the unit and use seeds to estimate variation within a dataset. We compare mechanisms on matched datasets and seeds and report the number of datasets on which a difference has a given sign. An exact two-sided test on five paired datasets cannot produce *p <* 0.0625, because the two most extreme of the 2^5^ = 32 sign patterns together have probability 2*/*32, so we report signs and effect sizes rather than *p*-values for the primary grid.

## 4 Results

### RQ1: Does fidelity predict leakage?

Fidelity does not predict leakage in this grid. The unprotected VAE and the unprotected Transformer both reach a gene-mean correlation of 0.998, while their worst-attack AUCs are 0.540 and 0.710 (Figure 2a and Table 1). The Transformer’s correlation is computed on its 256-feature panel, so the comparison is between two generators that each match the genes they model, not between equal fidelity on the same genes. The GAN has lower fidelity than the VAE (gene-mean 0.881, HVG 0.447) but a higher worst-attack AUC (0.598 against 0.540). Leakage also varies across datasets: over the 11 datasets, the unprotected Transformer ranges from 0.553 (common class) to 0.921 (xin), while the VAE stays within 0.527 to 0.590 (Figure 3a). The diffusion runs collapsed (gene-mean correlation 0.060), and we draw no conclusion about diffusion models from them.

One explanation for the gap between the VAE and the Transformer is that the VAE’s latent regularisation limits memorisation of individual cells. We compare architectures but do not vary the regularisation, so this explanation remains a hypothesis.

**Figure 3.**
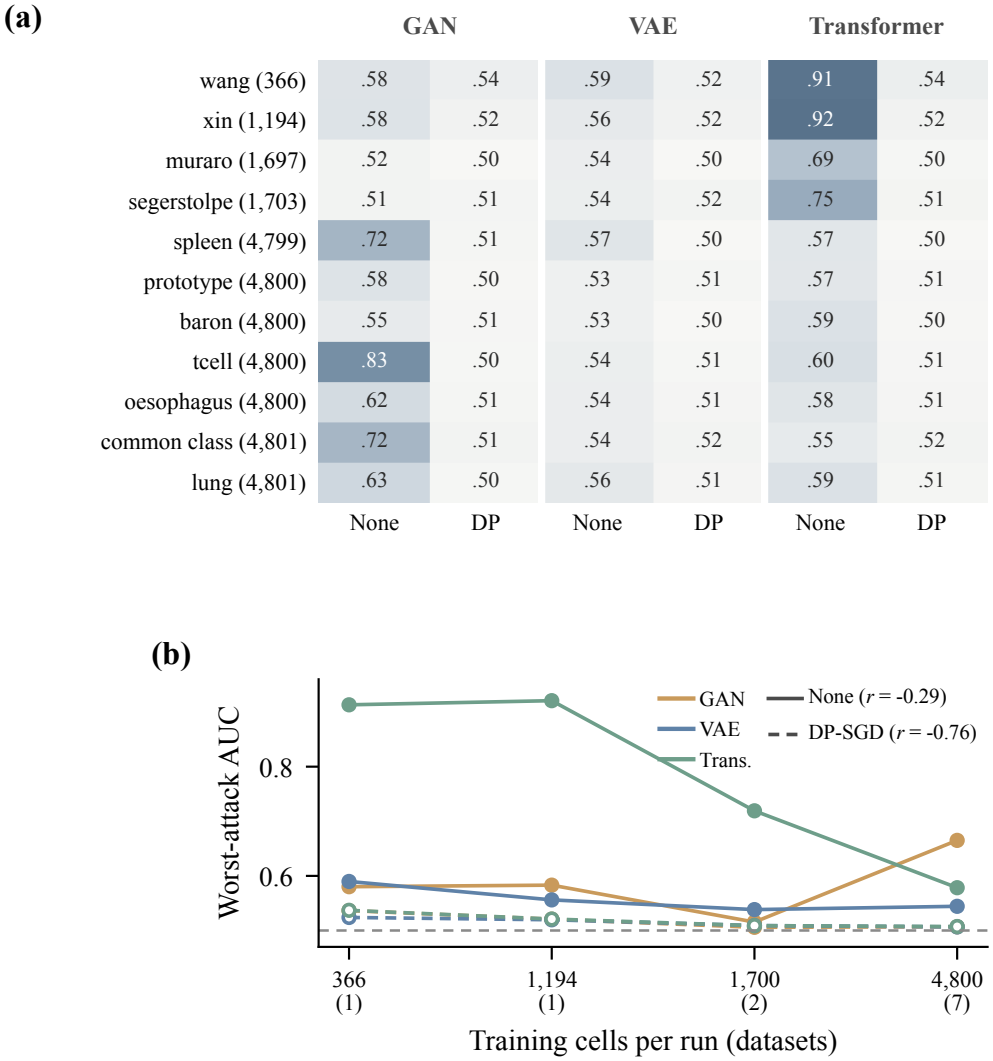
Leakage across datasets. (a) Worst-attack AUC per dataset, seed mean (mean training cells per run in parentheses). (b) Mean over datasets of similar size; *r*, Pearson correlation of the 33 model–dataset means with log size.

### RQ2: Does attacker access change the conclusion?

Attacker access reverses the ranking of generators by leakage. Without protection, the model-access attack reaches an AUC of 0.710 for the Transformer, 0.595 for the GAN, 0.584 for the diffusion model and 0.527 for the VAE, while the release-only attack reaches 0.535 for the VAE, 0.512 for the GAN, 0.510 for the diffusion model and 0.504 for the Transformer (Figure 2b). The VAE is the only generator whose release-only attack is stronger than its model-access attack, and the release-only attack gives the worst-attack AUC in 16 of the VAE’s 25 unprotected runs and in none of the Transformer’s. A recipient who holds only synthetic cells therefore faces the most leakage from the generator that a model-access audit of the primary grid ranks as the safest.

The reversal between the VAE and the Transformer holds on each of the 11 datasets (Table 2). The loss attack is stronger against the Transformer than against the VAE on all 11, and the nearest-neighbour attack is strongest against the VAE on all 11. The generator with the strongest loss attack, however, depends on the dataset. The loss attack is strongest against the Transformer on the five panels with 2,000 features, four of which are in the primary grid, and against the GAN on the six panels with 752 to 1,089 features, where it reaches 0.825 on tcell. The model-access ranking in Table 1 therefore depends on the datasets in the grid, whereas the release-only ranking is the same on every dataset.

The Transformer’s detection AUC is below 0.5 in 21 of its 25 unprotected runs (mean 0.395). A detector that scores below chance under cross-validation does not show that synthetic cells are indistinguishable from real ones; the per-run detectability *D* (Eq. 4) averages 0.611.

### RQ3: Does gradient clipping reduce leakage?

Gradient clipping at *C* = 1 has no material effect on leakage. On matched datasets and seeds (Figure 2c), the change in worst-attack AUC from no protection to clipping is −0.005 for the GAN (lower on four of five datasets, range −0.026 to +0.025), +0.003 for the VAE (higher on all five, at most +0.007), +0.001 for the Transformer and exactly zero for the diffusion model, whose clipped and unclipped runs are identical in all 25 pairs. Identical runs imply that the batch-gradient norm never exceeded the threshold. Adaptive clipping gives changes within the same range. The VAE’s increase has the same sign on all five datasets and so attains the smallest possible two-sided *p* of 0.0625. The GAN result does not reproduce the reduction reported by Hashimoto and Shimizu (2024) on genome sequences, a data type different from expression profiles. Clipping lowers the GAN’s HVG correlation from 0.447 to 0.414 and leaves the other generators’ fidelity unchanged.

### RQ4: What does DP-SGD change?

DP-SGD at *σ* = 1 and *C* = 1 lowers the worst-attack AUC to 0.508 to 0.512 in the primary grid (Table 1) and to 0.498 to 0.537 across the 11 datasets for the three generators that trained (Figure 3a). The accountant reports *ε* between 7.4 (baron and tcell) and 17.6 (xin), because the sampling rate of a fixed batch of 64 cells is larger for a smaller dataset. Under DP-SGD, the worst-attack AUC correlates with the logarithm of the training-set size (*r* = −0.76 over 33 model–dataset pairs), and without protection the correlation is weaker (*r* = −0.29, *p* = 0.11; Figure 3b).

In the DP sweep, the accountant returns *ε* = ∞ at *σ* = 0.2, yet the worst-attack AUC on xin and baron is 0.502 to 0.510 for the three generators that trained, against 0.542 to 0.756 without protection (Figure 4c). Increasing *σ* to 4 lowers *ε* to 1.8 without lowering the attack AUC further. DP-SGD with little noise thus already brings these attacks to chance, and a near-chance result from these attacks is consistent with any of the formal budgets in the sweep, including none. Varying *C* at *σ* = 1 leaves *ε* at 12.5 and the AUC of the three generators between 0.504 and 0.513.

**Figure 4.**
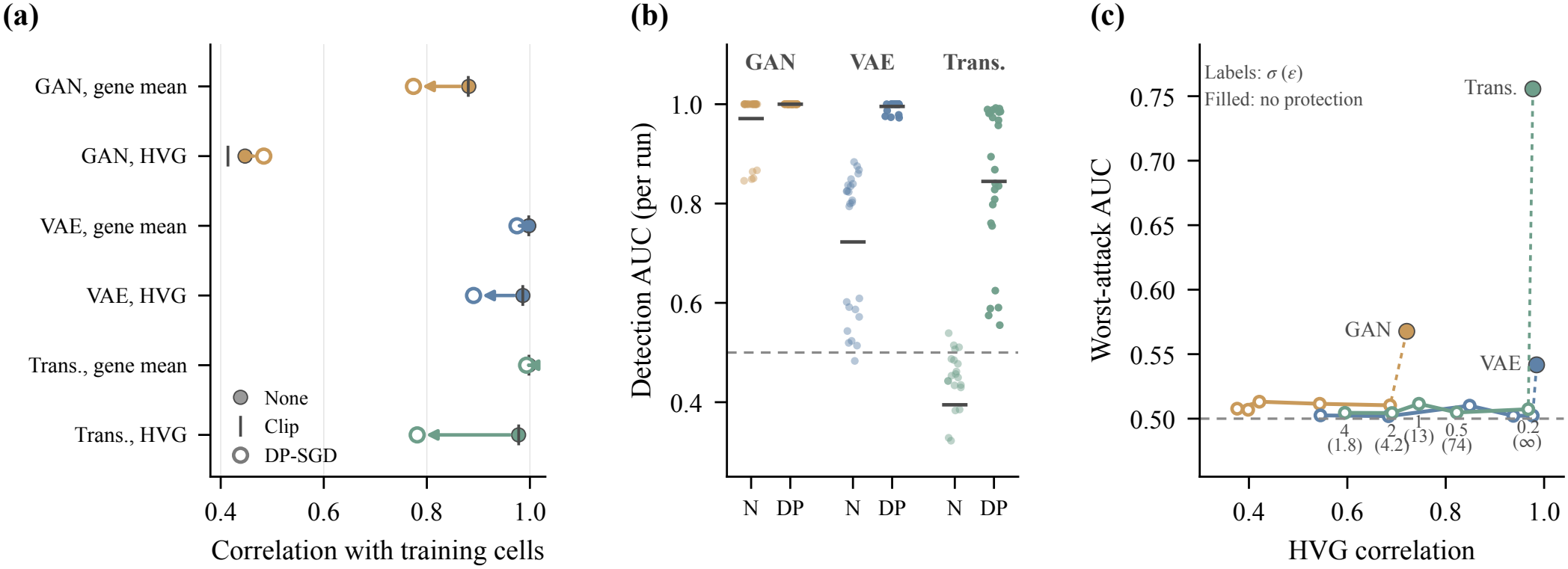
What DP-SGD changes. (a) Mean fidelity in the primary grid without protection (filled), with clipping (tick) and with DP-SGD (hollow). (b) Detection AUC per run; bars, mean. (c) HVG correlation against worst-attack AUC along the noise sweep on xin and baron (*C* = 1, three seeds); labels, *σ* with *ε* at *δ* = 10^*−*5^.

Without protection, the attacker advantage at the median threshold (Eq. 3) averages 0.267 for the Transformer and 0.054 for the VAE in the primary grid (Table 1), and it reaches 0.571 in one Transformer run on wang. Under DP-SGD at *σ* = 1, the mean advantage is 0.014 to 0.022 in the primary grid. Single runs on wang, the smallest dataset (366 training cells per run), still reach 0.091 to 0.145 for the three generators that trained, so a near-chance mean does not exclude a measurable advantage in an individual run on a small dataset.

The noise lowers fidelity on the highly variable genes more than on the gene means (Figure 4a). In the primary grid, the Transformer’s HVG correlation drops from 0.978 to 0.781 and the VAE’s from 0.986 to 0.891, while their gene-mean correlations stay at 0.994 and 0.975. In the sweep, the Transformer’s HVG correlation falls with every increase in *σ*, from 0.968 at *σ* = 0.2 to 0.595 at *σ* = 4, so the noise that lowers *ε* also lowers fidelity without a measurable change in these attacks (Figure 4c). DP-SGD also makes the releases easier to detect: the mean detection AUC rises from 0.395 to 0.845 for the Transformer and from 0.723 to 0.995 for the VAE (Figure 4b). Within each architecture, DP-SGD training takes 1.8 to 2.9 times longer and raises peak memory from 88–112 MB to 880–946 MB for the GAN, the VAE and the diffusion model; the Transformer’s peak memory changes from 472 to 482 MB.

### Implications for synthetic-data forensics

The conclusions available to an examiner depend on access. A recipient who holds only the synthetic cells can run the nearest-neighbour attack, which in this audit finds the most leakage for the VAE; that result measures the risk from this attack only, not from attacks the recipient did not run. A party that hosts the model, or anyone who obtains a leaked model, can run the loss attack, which finds the most leakage for the Transformer on the 2,000-feature panels and for the GAN on the others. A provider who claims formal protection should state *ε, δ*, the accountant, the sampling scheme and the scope of the guarantee, and an examiner can check those inputs without attacking the model. For all three parties, a low attack AUC is a lower bound on leakage, and the *σ* = 0.2 runs show that it can coexist with no formal guarantee. Under DP-SGD, real-vs-synthetic detection rises while membership leakage falls, so a release that is hard to detect can still leak, and a release that resists these attacks can be easy to detect.

### Choosing a training mechanism

Gradient clipping without noise leaves fidelity, leakage and training time almost unchanged and gives no formal guarantee. DP-SGD at *σ* = 1 gives *ε* between 7.4 and 17.6 under the assumptions of the accountant and brings the attacks in this benchmark to chance; it also lowers the Transformer’s HVG correlation from 0.978 to 0.781, raises the VAE’s detection AUC to 0.995 and lengthens training by a factor of 1.8 to 2.9. Because *σ* = 0.2 already brings these attacks to chance, the choice of *σ* within DP-SGD determines the formal guarantee and the loss of fidelity but not the measured attack outcome.

## 5 Related Work

### Membership inference against generative models

Shokri et al. (2017) introduced membership inference against classifiers, and Yeom et al. (2018) related its success to overfitting through a loss-threshold attack. For generative models, Hayes et al. (2019) attacked GANs with a discriminator, Hilprecht, Härterich, and Bernau (2019) used Monte Carlo distance estimates on generated samples, and Chen et al. (2020) organised attacks by the adversary’s access, from released samples alone to full model parameters. van Breugel et al. (2023) detect local overfitting by comparing the synthetic density with a reference density. Carlini et al. (2022) calibrate per-example scores with shadow models trained with and without the target, and report true-positive rates at low false-positive rates. For tabular synthetic data, Stadler, Oprisanu, and Troncoso (2022) find that synthetic releases do not give a predictable privacy gain and that outlier records remain exposed.

### Differentially private training

DP-SGD clips each example’s gradient and adds Gaussian noise to the sum, and a privacy accountant converts the noise scale, sampling rate and number of steps into an (*ε, δ*) guarantee (Abadi et al. 2016; Mironov 2017; Dwork and Roth 2014). Opacus provides per-sample gradients and accounting for PyTorch models (Yousefpour et al. 2021). Jagielski, Ullman, and Oprea (2020) show that empirical attacks give lower bounds on privacy loss and can be far from the formal bound. Clipping the norm of the batch gradient without noise is a different operation: it limits the update size but does not bound the contribution of any single example and gives no formal guarantee.

### Synthetic genomic data

Generative models for scRNA-seq include the variational model of Lopez et al. (2018) and foundation models such as scGPT (Cui et al. 2024). Homer et al. (2008) showed that aggregate genotype statistics can reveal whether an individual contributed to a DNA mixture, a result that established membership as a genomic privacy concern. Hashimoto and Shimizu (2024) evaluated gradient clipping for a GAN on human genome sequences. GenomeSafeBench differs in modality (expression rather than genome sequences) and in the number of generator families and datasets, and it reports formal accounting separately from attack outcomes.

## 6 Limitations and Reporting Checklist

### Limitations

The audit treats cells, not donors, as the protected unit. It uses two distinct attacks, one of which needs model access, and the worst attack is chosen using the labels. The 11 public datasets contribute at most 6,000 cells per run, and fidelity is measured against training cells with expression statistics rather than downstream biological analyses. Per-cell attack scores were not saved, so we report dataset-level spreads but not true-positive rates at low false-positive rates (Carlini et al. 2022). The diffusion model collapsed. The reported *ε* assumes Poisson sampling that the runs did not use and does not cover preprocessing fitted on training cells. These observations concern synthetic tabular expression data; we do not claim that they transfer to images, audio or text without experiments on those modalities.

### Reporting checklist

From these results we derive a short checklist for membership-inference audits of synthetic data: (a) name the protected unit and the split unit; (b) state the attacker’s access for each attack; (c) compare mechanisms on matched datasets and seeds; (d) define the aggregation and the worst-attack rule; (e) count runs per cohort and list failures; (f) state the accountant inputs and sampling scheme for every *ε*; and (g) report detectability with its orientation.

## 7 Conclusion

GenomeSafeBench audits synthetic scRNA-seq generators on four separate axes. In 736 completed runs, attacker access reversed the ranking of generators by leakage, global gradient clipping had no material effect on matched comparisons, and DP-SGD brought the attacks to chance both with and without a finite privacy budget while lowering HVG fidelity and making the release easier to detect. A synthetic-data audit therefore needs to report which adversary each number assumes and which formal budget, if any, stands behind it. Saving per-cell attack scores and donor identifiers would allow low false-positive-rate analysis and donor-level splits in future versions of the benchmark.

## Acknowledgments

We thank Karin Dorman, instructor of BCBIO 401 (Bioinformatics of Sequences) at Iowa State University, for helpful discussions on this work.

